# Hyaluronan accelerates hIAPP aggregation but limits its cytotoxicity in cell-based systems

**DOI:** 10.64898/2026.12.01.770501

**Authors:** Janyne Koepke, J. Josh Castillo, Alfred C. Aplin, Pamela Y. Johnson, Christina Chan, Rehana Akter, Daniel P. Raleigh, Thomas N Wight, Rebecca L. Hull-Meichle

## Abstract

Hyaluronan is a glycosaminoglycan enriched in the extracellular matrix of type-2 diabetes islets. In healthy islets, low levels of hyaluronan are found on the islet border and around capillaries, where it contributes to structural and mechanical stability, and local immunomodulation. Previous type-2 diabetes studies have documented elevated hyaluronan deposition between capillaries and beta cells, the same location as islet amyloid polypeptide (IAPP) aggregates, but the functional relationship between IAPP and hyaluronan has not been explored. Here, we examine hyaluronan’s role in IAPP accumulation and toxicity using histology and *in vitro* tissue culture approaches. We confirm that hyaluronan and IAPP colocalize in transgenic mouse islets, and that exogenous IAPP stimulates hyaluronan synthesis from primary and immortalized rodent islet endothelial cells through inflammatory and aggregation-dependent mechanisms. We also found that hyaluronan accelerates IAPP fibril formation but attenuates its toxicity toward the immortalized INS-1 beta cell line. Our data suggest that IAPP aggregation stimulates hyaluronan production from endothelial cells, while hyaluronan stimulates IAPP’s aggregation into inert deposits. This mechanism represents a feedforward response to proinflammatory stimuli and has the potential to reduce IAPP toxicity *in situ*.

## Introduction

Pancreatic beta cells produce and release insulin, a critically important hormone that maintains systemic glucose homeostasis. Beta cell function is influenced by their complex microenvironment, including soluble signals from neighbouring endocrine, endothelial, and stromal vascular cells, and anchorage signals from insoluble macromolecules in the extracellular matrix (ECM) [1,2]. The islet ECM is largely comprised of a laminin- and collagen-rich vascular basement membrane [3,4], with additional glycosaminoglycans and integrins contributing to ECM structure and signalling capabilities [5]. ECM is primarily synthesized by islet endothelial cells, which are also a key source of trophic factors and signalling molecules that support beta cell function [4,6]. Should the islet ECM become too stiff (as in fibrosis) or too soft (as in swelling), glucose-dependent insulin release from beta cells is greatly compromised [5]. As such, changes in microvascular health or ECM composition can negatively affect beta cell health.

In type-2 diabetes (T2D), beta cell function is compromised, and the islet ECM and microvasculature are extensively remodelled [7–9]. Of note, islet amyloid polypeptide (IAPP), a molecule cosecreted with insulin from beta cells [10], can form dense and insoluble aggregates between beta cells and capillaries [11]. IAPP deposits are observed in a majority of T2D autopsy samples [12,13], correlate with altered capillary morphology [14], and exert direct cytotoxic effects on beta cells and endothelial cells *in vitro* [11,15,16]. Since rodent IAPP is non-amyloidogenic, transgenic expression of human IAPP (hIAPP) in mice is required to study this aspect of T2D pathophysiology *in vivo* [11,17–20]. In hIAPP-expressing mice, amyloid accumulates between beta cells and endothelial cells, contributing to vascular destabilization and impaired vasomotion [20].

Not only does amyloid fibril formation stimulate ECM remodelling [21], but ECM composition can also influence hIAPP fibril formation [22]. Perlecan and other sulphated glycosaminoglycans, for example, stimulate hIAPP’s accumulation into cytotoxic structures and exacerbate beta cell stress [22–24]. Previous studies have observed the accumulation of the non-sulphated glycosaminoglycan hyaluronan in T2D human islets [25], and in islets from hIAPP transgenic mice [26]. Hyaluronan is found at low levels in healthy mouse and human islets [25,27–29], although it is generally concentrated in the peri-islet border [29]. Hyaluronan is understood to support insulin release [30], and fine-tune islet mechanical stability [31]. However, increased intra-islet hyaluronan deposition is associated with hyperglycemia and macrophage infiltration in rodent models of diabetes [31,32]. In other tissue beds, excess hyaluronan plays an established role in immunomodulation, immune cell adhesion, and the pathogenesis of inflammation [33]. In models of T2D, hyaluronan appears to accumulate between capillaries and beta cells, with a staining pattern highly reminiscent of IAPP deposition [26].

Neither the spatial nor functional link between these molecules has been studied, and hyaluronan’s role in hIAPP-induced toxicity is unclear. In molecular studies of the Alzheimer’s associated peptide Aβ, however, hyaluronan stimulates Aβ amyloid plaque formation [34,35], suggesting a possible interaction between hyaluronan and other fibrilogenic peptides like hIAPP. Here, we investigate the relationship between IAPP and hyaluronan to determine whether hyaluronan accumulation contributes to hIAPP fibril formation or cytotoxicity *in vitro*.

## Materials and Methods

### Mouse Pancreas Affinity Histochemistry

4 µm paraffin-embedded pancreas sections were prepared from male hIAPP transgenic mice (C57BL/6xDBA/2J mice with hemizygous hIAPP expression; hIAPP-TG) after one year of high-fat feeding. We selected male mice for histology because over 80% of males, compared with 10% of female hIAPP-TG mice, develop amyloid deposits after one year of high-fat feeding (18% energy from fat) [17]. Note that these tissue samples were generated as part of a previous study and in accordance with Seattle VA Puget Sound Health Care System’s Institutional Animal Care and Use Committee [19]. After deparaffinization, slides were blocked for one hour in TBS with 1% w/v BSA, incubated overnight (4°C) with biotinylated 5 μg/ml hyaluronan-binding protein [36], and counterstained with 4 µg/ml streptavidin-AF546 for 30 minutes. Slides were then stained with the amyloid counterstain thioflavin S (0.5% w/v, Sigma), differentiated with 70% EtOH, and mounted with Fluorogel (ThermoFisher). All samples were visualized on a widefield Nikon NiE microscope using a PlanApo 20X (NA 0.75) objective.

### Rat Islet Endothelial Cell Isolation

Primary islet endothelial cells were isolated from male Sprague-Dawley rats, as previously described [11]. Briefly, islets were isolated using a standard approach, hand-picked from residual exocrine tissue, and dissociated into single cells using a non-enzymatic cell dissociation solution (Sigma-Aldrich). Endothelial cells were then purified using anti-CD31 conjugated magnetic beads (Miltenyi Biotec) and cultured on collagen-IV coated tissue culture plates (Corning) in Endothelial Basal Media (Lonza) supplemented with 10% FBS, 100 U/ml penicillin, 100 μg/ml streptomycin, and 100 µg/mL Endothelial Cell Growth Supplement (Sigma-Aldrich). Rat work was approved by Seattle VA Puget Sound Health Care System’s Institutional Animal Care and Use Committee. This study included passage 1 rat islet endothelial cells from four animals, as described below.

### Cell Culture

MS-1 cells (mouse islet endothelial cells; CVCL_6502, passages 4-6) and INS-1 cells (rat insulinoma; CVCL_0352; passages 50-53) were maintained in RPMI 1640 containing 10% FBS, 1 mmol/l sodium pyruvate, 100 U/ml penicillin, and 100 μg/ml streptomycin complete media. MS-1 and INS-1 cells were plated at 15,000 and 30,000 cells/cm^2^, respectively, and cultured for 2-3 days, while primary rat islet endothelial cells were maintained on Collagen IV-coated plates at 15,000 cells/cm^2^ and cultured for 6 days before the experiments outlined below.

### Cell Treatments

MS-1 or primary rat islet endothelial cells were treated with hIAPP (0-20 µmol/l, synthesized by Dr. Daniel Raleigh), non-amyloidogenic rodent IAPP (0-20 µmol/l, Bachem) or vehicle (Tris buffer) in the presence of the amyloid aggregation inhibitor Congo red (200 µmol/l, Sigma-Aldrich) or its vehicle control (0.1% v/v DMSO). Existing MS-1 cell samples were also analyzed in this study. Briefly, these MS-1 cells were cultured with hIAPP in the presence of DMSO vehicle (0.1% v/v) or the TLR2/4 inhibitor OxPAPc (30 μg/ml, InvivoGen), as described previously [11]. In follow-up experiments, MS-1 cells were cultured with 10 μg/ml LPS (Sigma-Aldrich) or Pam3CSK4 (InvivoGen) to directly stimulate TLR4 or TLR1/2, respectively. Media samples were collected from primary rat islet endothelial cells after 48 hours of exposure to hIAPP or control conditions to determine hyaluronan production. Cells from all experiments were lysed for RNA extraction.

INS-1 cells were treated (in triplicate) with vehicle (TBS), hIAPP (20 µmol/l) with added hyaluronan (6 µg/ml) or dextran (6 µg/ml) to achieve a 2000:1 ratio, as described below in the Thioflavin T assay subsection. After 48 hours of culture, cell viability was assessed using the Cell Titer Fluor (CTF) kit (Promega), as described previously [11]. All viability results are summarized in **Supporting Figure 1**.

### qPCR

Total RNA was extracted from cells (High Pure RNA Kit; Roche) and reverse transcribed (High-Capacity cDNA Reverse Transcription Kit; ThermoFisher). For all cDNA samples, validated TaqMan primer-probe assays (Table 1) were used, and samples were analyzed in triplicate. *Ppib* was used as the housekeeping gene, and relative expression was calculated using the ΔΔCt method [37].

**Table 1:** qPCR primer-probe assays.

| Target | Rat primer/probe assay (for primary cells) | Mouse primer/probe assay (for MS-1 cells) |
|---|---|---|
| *Has 1* | Rn01455687_g1 | Mm00468496_m1 |
| *Has 2* | Rn00565774_m1 | Mm00515089_m1 |
| *Has 3* | Rn01643950_m1 | Mm00515092_m1 |
| *Ppib* | Rn03302274_m1 | Mm00478295_m1 |

### Hyaluronan assay

Hyaluronan concentration in media samples was analyzed by enzyme-linked assay, as previously described [38]. Briefly, free hyaluronan was released from samples via overnight incubation with pronase (0.5 mg/ml at 37°C) followed by heat inactivation. Equal volumes of sample and biotinylated-hyaluronan binding protein were added to 96-well plates (coated with hyaluronan crosslinked to BSA in-house) and incubated for 1 hour. Plates were then incubated with streptavidin-HRP, followed by a 30-minute incubation with peroxidase substrate (0.03% H_2_O_2_, 0.5mg/ml 2,2’-azinobis (3-ethylbenzthiazoline sulfonic acid) in 0.1 mol/l sodium citrate, pH 4.2). Reactions were terminated with 2 mmol/l sodium azide before reading OD_405_ and interpolating hyaluronan concentrations from a standard curve.

### Fibril formation assay

The hIAPP fibril formation assay was adapted from our previously published protocol [23]. Briefly, IAPP stock solution (1.6 mmol/l) was reconstituted immediately prior to use to ensure no aggregates were present at baseline. Endotoxin-free hyaluronan (∼500 kDa; LifeCore Biomedical) and size-matched dextran (500 kDa, ThermoFisher) were prepared as stock solutions at 1.5 g/ml and combined with hIAPP at a 2000:1 IAPP: hyaluronan (w/w) ratio, or matched IAPP: dextran ratio. This ratio was determined empirically to ensure that both the lag phase and maximal fibril formation were well resolved within the 132-hour assay period. Thioflavin T (4 µmol/l) was added to samples, and fibril formation was assessed in triplicate by fluorescence at 450 nm/480 nm. For the kinetic assay, data were collected every 10 min over 132 hours. Note that to resolve the lag phase in the presence of hyaluronan + IAPP, the assay was performed at room temperature (instead of 37 °C as in the originally published protocol) to account for the longer-than-usual lag time for the IAPP-alone positive control.

### Statistics

Statistical analysis was conducted using GraphPad Prism 10. All data are presented as mean ± SEM with individual data points superimposed (bar charts), or as violin plots with median and quartiles to visualize data distribution. For comparisons between three or more groups, we used an Ordinary one-way ANOVA with Dunnett’s correction for multiple comparisons. Statistical significance is denoted by asterisks where * p<0.05, ** p<0.01, *** p<0.001, and ****p<0.0001.

## Results

Through immunofluorescence microscopy of pancreas samples from hIAPP-TG mice, we confirmed that intra-islet hyaluronan colocalizes with intra-islet amyloid deposits (**Figure 1**). Our previous investigations have demonstrated that hIAPP deposition compromises microvascular function and stability [20]. As such, we examined the effects of hIAPP (amyloidogenic) and rat IAPP (rIAPP, non-amyloidogenic) on the expression of hyaluronan synthase genes *Has1, Has2,* and *Has3* in rodent islet endothelial cells. hIAPP treatment resulted in a dose-dependent increase in *Has2* and *Has3* expression in immortalized MS-1 cells, but *Has1* was not detectable (**Figure 2A**). In primary rat islet endothelial cells, hIAPP, but not non-amyloidogenic rIAPP, increased *Has1, Has2,* and *Has3* expression (**Figure 2B**). Finally, we observed a significant increase in hyaluronan production from primary rat endothelial cells treated with hIAPP (**Figure 2C**). These results suggest that IAPP increases hyaluronan production from endothelial cells at the level of *Has* mRNA expression, and that these effects depend on hIAPP’s amyloidogenic properties.

**Figure 1.**
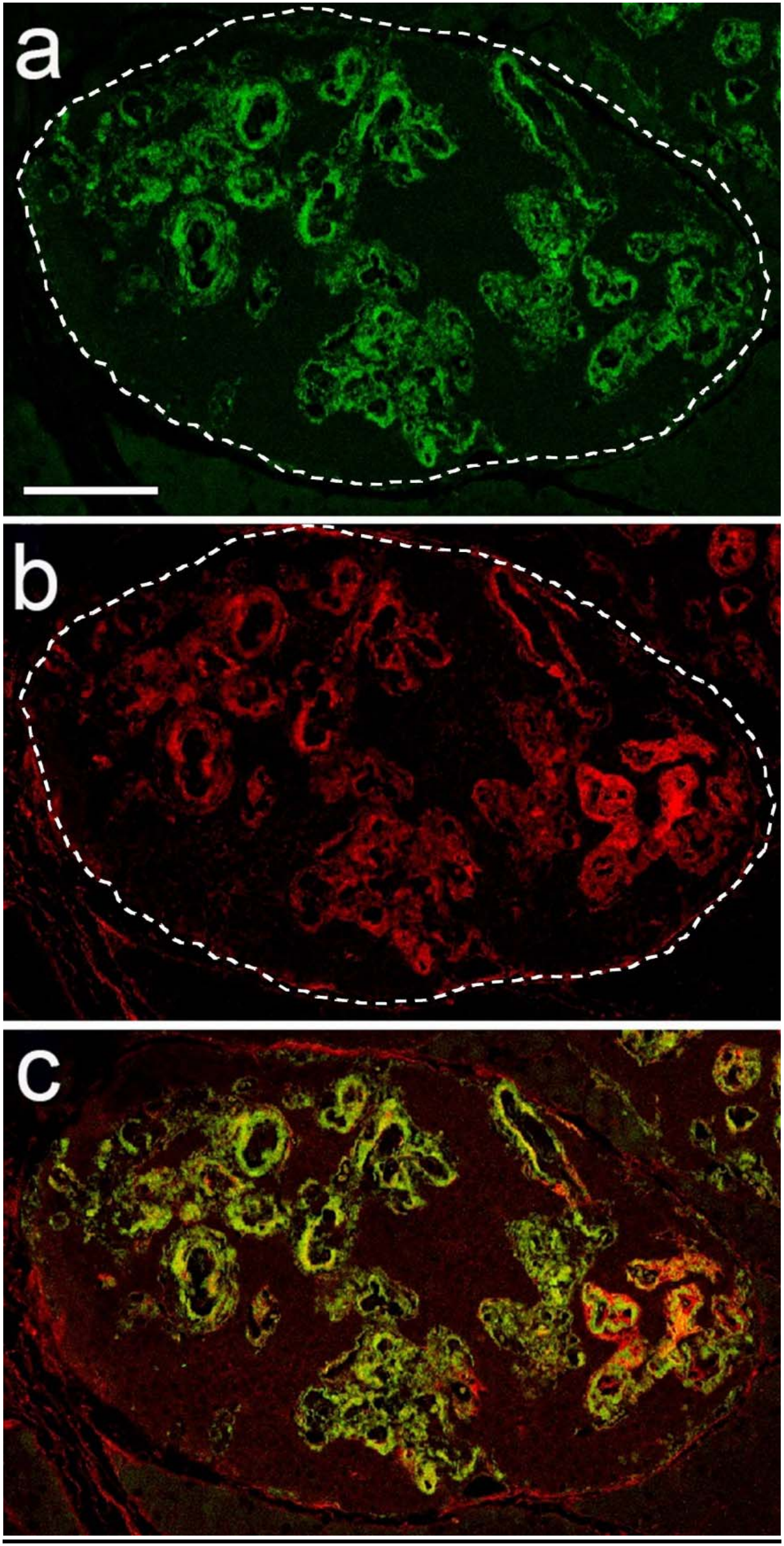
Amyloid (green; A) and hyaluronan (red; B) are colocalized (C) in an islet from a hIAPP-transgenic mouse (staining is representative of islets from 3 amyloid-laden mice). Scale = 100 µm; the dotted line indicates the islet border.

**Figure 2.**
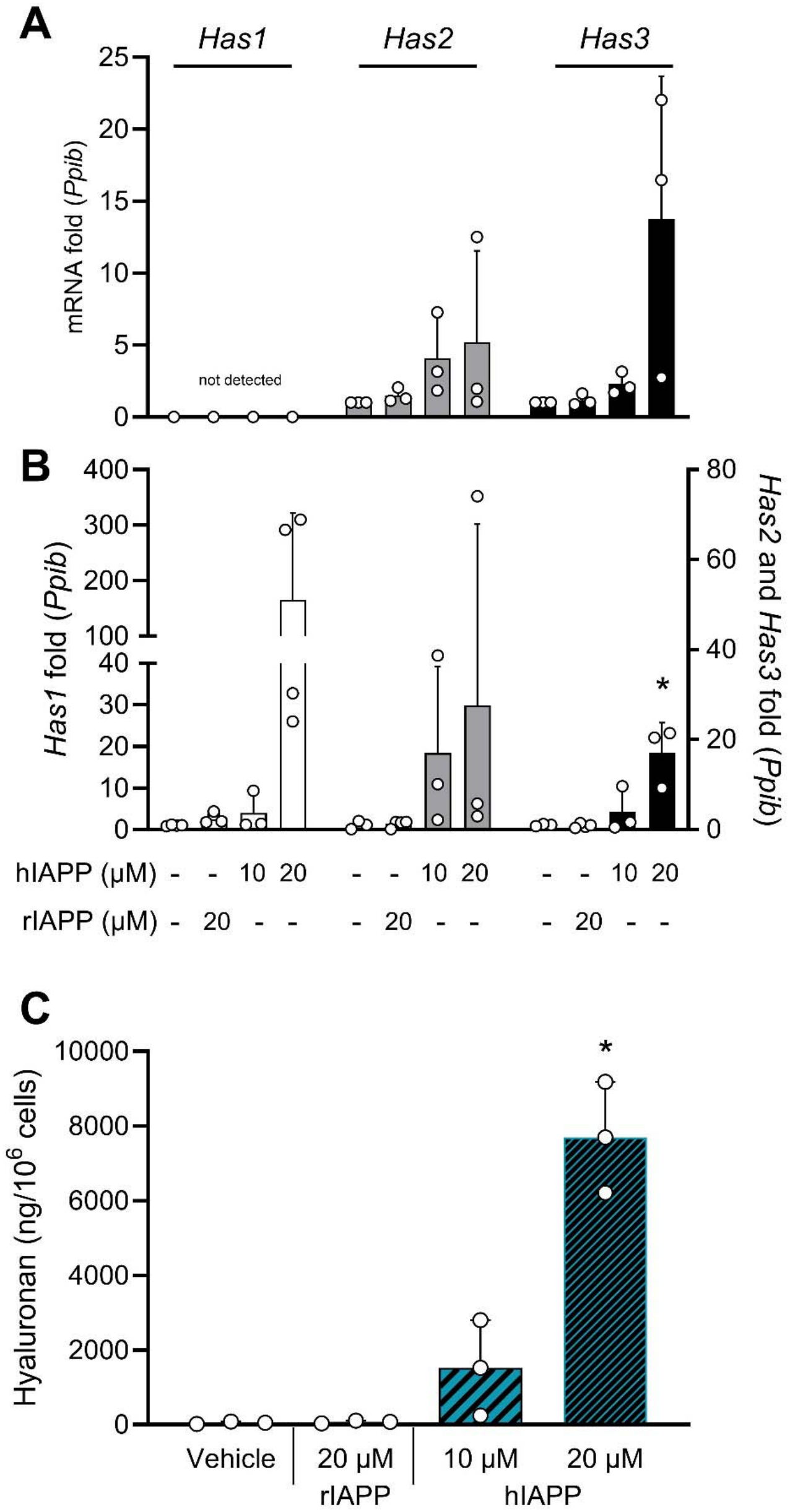
hIAPP treatment in MS-1 cells (a) and primary rat islet endothelial cells (b,c) increases *Has* mRNA (a,b) and hyaluronan production (c). n=3-5 individual cell preparations; *p<0.05 vs vehicle.

We next sought to determine whether the aggregation and/or proinflammatory effects of hIAPP are necessary to stimulate hyaluronan synthesis from islet endothelial cells. Using MS-1 cells, we found that hIAPP-induced *Has2* and *Has3* expression was attenuated by the amyloid aggregation inhibitor Congo Red (**Figure 3**). Furthermore, Congo Red attenuates hIAPP-mediated toxicity of MS-1 cells (**Supporting Figure 1**). The TLR2/4 inhibitor OxPAPc also inhibited hIAPP-mediated *Has2* and *Has3* upregulation (**Figure 4A, B, D**), although it did not rescue cell viability (**Supporting Figure 1**). Despite this, TLR activation by LPS (TLR4-specific) or Pam3CSK4 (TLR1/2-specific) was not sufficient to upregulate *Has2* or *Has3* expression (**Figure 4C**). Overall, these data suggest that hIAPP stimulates hyaluronan synthesis through aggregation-dependent and proinflammatory mechanisms, although fibril formation is necessary for these transcriptional effects.

**Figure 3.**
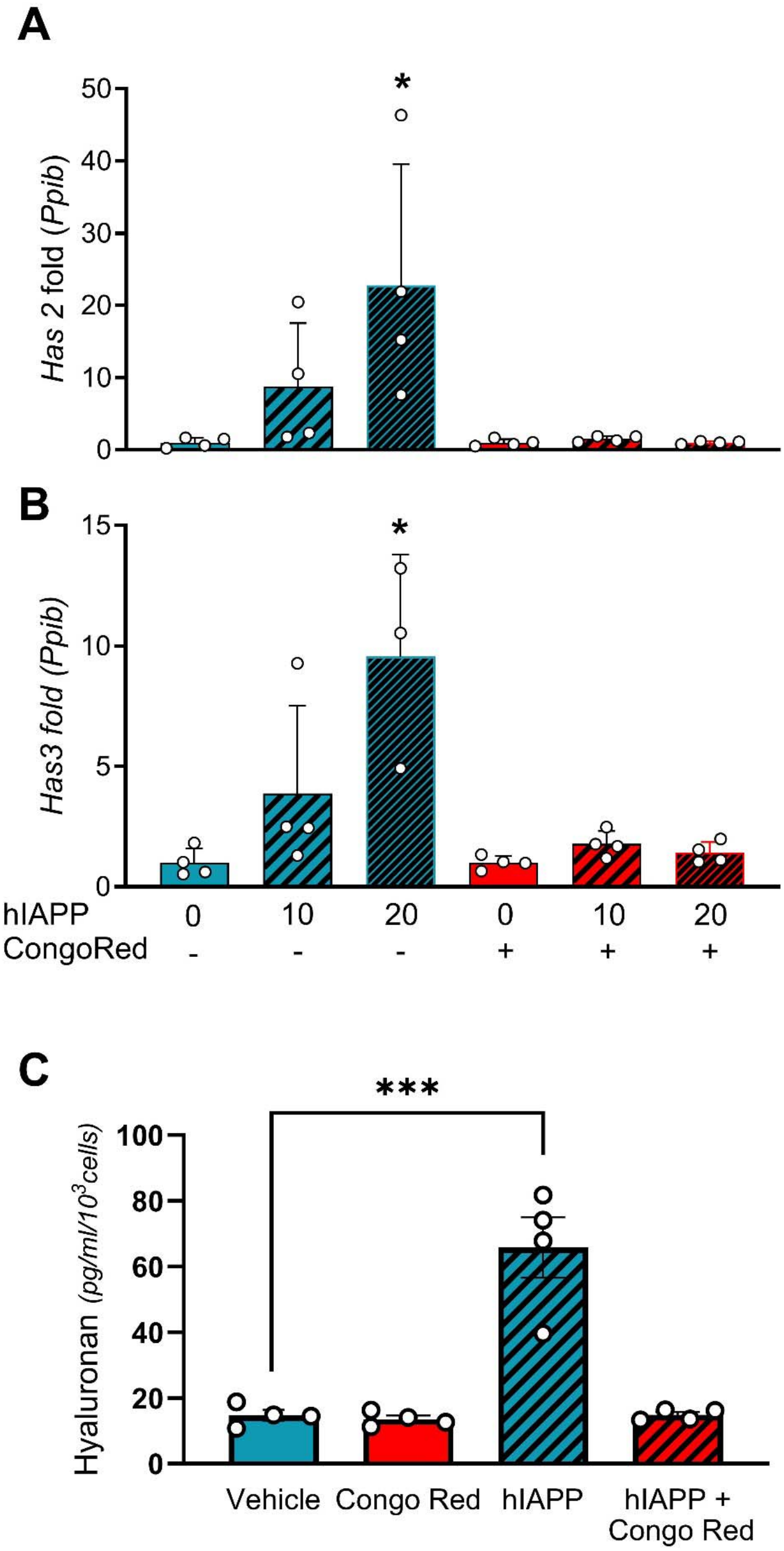
Effect of 200 µmol/l Congo red on hIAPP-induced *Has* mRNA levels (a,b) and hyaluronan production (c) in MS-1 cells. n=3-5 cell passages; Ordinary one-way ANOVA with Dunnett correction for multiple comparisons, n= 4 cell passages; all data are presented as mean ± SD and analyzed by Ordinary one-way ANOVA with Dunnett’s multiple comparisons, where asterisks denote statistical significance (* p<0.05, ** p<0.01, *** p<0.001, and **** p<0.0001).

**Figure 4.**
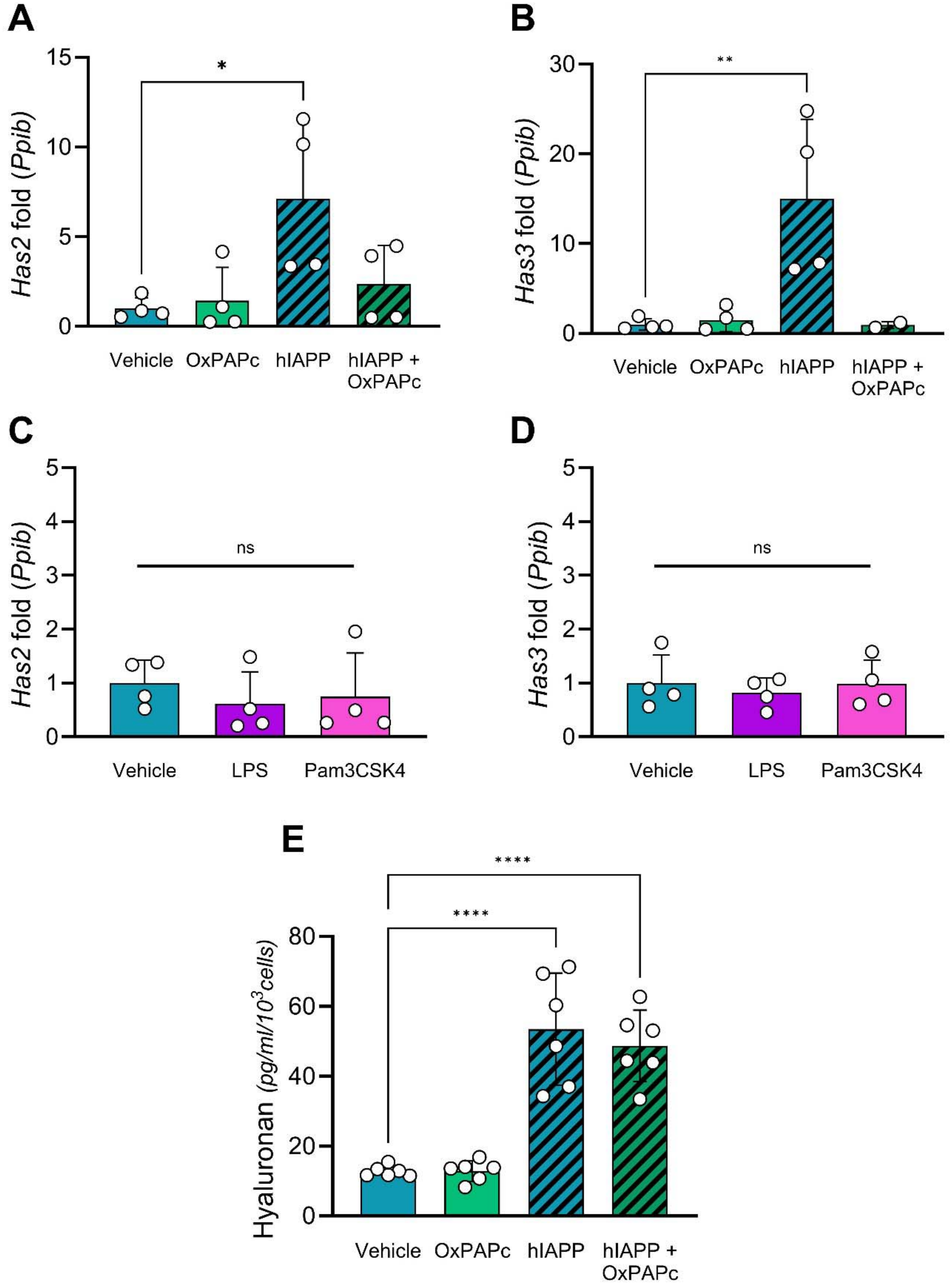
Hyaluronan synthase gene (*Has2, Has3*) expression and hyaluronan production in MS-1 cells after Toll-Like Receptor (TLR) modulation. qPCR of *Has2* (A) or *Has3* (B) from MS-1 treated with 20µmol/l hIAPP in the presence or absence of the TLR2/4 inhibitor OxPAPc (30µg/ml). qPCR of *Has2* (C) or *Has3* (D) from MS-1 treated with the TLR4 activator LPS (10µg/ml) or the TLR1/2 activator Pam3CSK4 (10µg/ml). Hyaluronan produced by MS-1 treated with 20µmol/l hIAPP in the presence or absence of the TLR2/4 inhibitor OxPAPc (30µg/ml). n = 4-7 cell passages; all data are presented as mean ± SD and analyzed by Ordinary one-way ANOVA with Dunnett’s multiple comparisons, where asterisks denote statistical significance (* p<0.05, ** p<0.01, *** p<0.001, and **** p<0.0001).

Glycosaminoglycans are understood to stimulate fibril formation from amyloidogenic peptides [22,34,35], and hyaluronan can stimulate Aβ amyloid formation in certain models of Alzheimer’s disease [34,35]. As such, we evaluated the effect of hyaluronan on hIAPP aggregation *in vitro*. 500kDa hyaluronan dramatically accelerated the rate of hIAPP fibril formation, and this effect was not observed in hIAPP-only or hIAPP with molecular weight-matched dextran conditions (**Figure 5A, B**). Furthermore, hyaluronan significantly increased the maximum Thioflavin T fluorescence, consistent with increased total fibril formation compared to all other hIAPP-containing conditions (**Figure 5A, C**). This effect was not observed with lower molecular weight hyaluronan, which had no appreciable effect on the rate or plateau of fibril formation compared to its size-matched dextran control (**Supporting Figure 2**).

**Figure 5.**
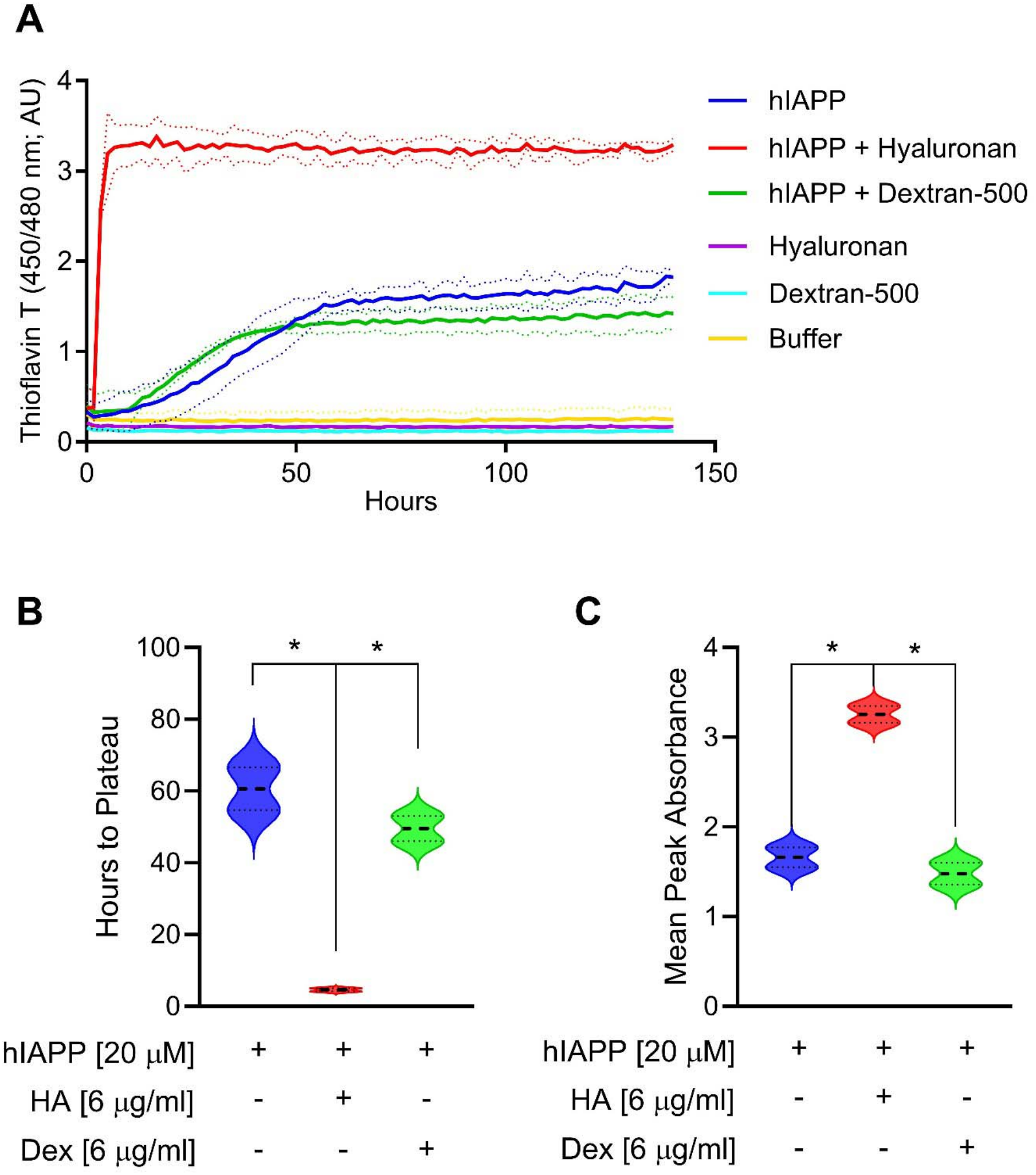
hIAPP Fibril formation assay. (A) Fibril formation over 132 hours as measured by Thioflavin T fluorescence (450/480nm) in the presence or absence of 500kDa hyaluronan (HA) or size-matched dextran (Dex). Data are plotted as mean (solid line) with standard deviation (dotted line), n=3 replicates (each conducted in technical triplicate) per condition. Time to plateau (B) and mean peak fluorescence (C) were computed from kinetic traces and compared by Ordinary one-way ANOVA with Dunnett’s multiple comparisons, where statistical significance is denoted by asterisks (* p<0.05).

Hyaluronan is documented to play both beneficial and detrimental roles in islet health, with inhibition of hyaluronan synthesis considered protective for beta cells [25,39]. As such, we sought to determine whether hyaluronan enhances or impairs hIAPP’s cytotoxicity towards beta cells by assessing the effect of co-incubation of hyaluronan and hIAPP on INS-1 cell viability. Under vehicle conditions, hIAPP was highly cytotoxic to beta cells, and hIAPP with Dextran-500 showed similar toxicity, confirming that size-matched dextran did not influence hIAPP-mediated cell death. Treatment of INS-1 cells with hIAPP and hyaluronan strikingly attenuated hIAPP-mediated cytotoxicity (**Figure 6**). Together, these results suggest that hyaluronan can reduce hIAPP’s cytotoxicity by promoting fibril formation.

**Figure 6.**
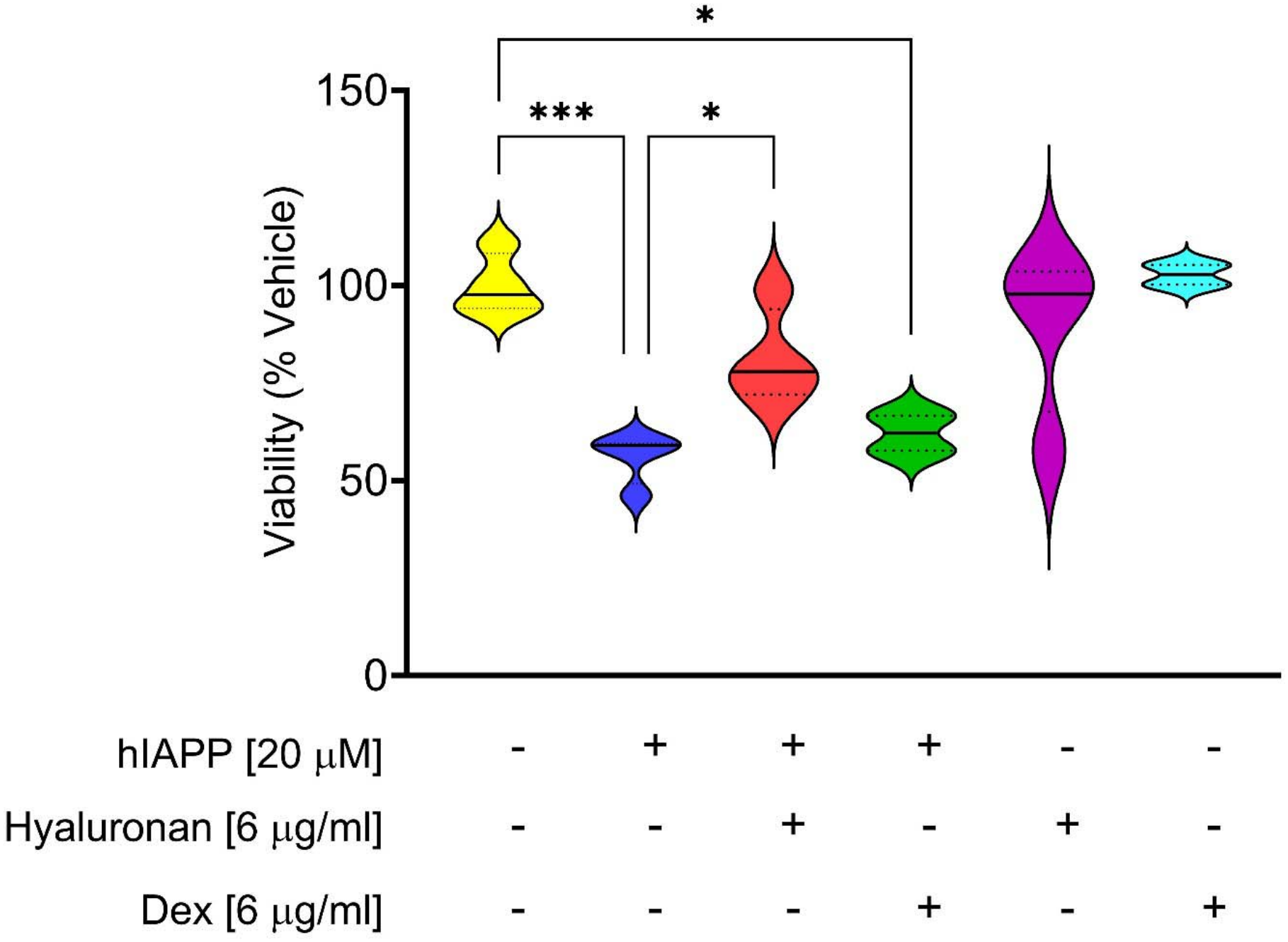
Viability of INS-1 cells cultured in the presence of hIAPP alone or with hyaluronan or Dextran-500 (Dex). n=4 cell passages in vehicle, hIAPP, and hyaluronan conditions; n=2 cell passages in dextran-alone conditions; data were analyzed by Ordinary one-way ANOVA with Dunnett’s multiple comparisons, where statistical significance is denoted by asterisks (* p<0.05, ** p<0.01, and *** p<0.001).

## Discussion

In this study, we investigated the role of hyaluronan in hIAPP deposition and toxicity. We confirmed that hyaluronan colocalizes with amyloid in hIAPP-TG mouse islets, and that hIAPP stimulates *Has* gene transcription and hyaluronan production from endothelial cells in an hIAPP aggregation-dependent manner. The upregulation of *Has2/3* mRNA in MS-1 cells was attenuated by Congo Red (an amyloid aggregation inhibitor) and OxPAPc (a TLR2/4 antagonist), but *Has2/3* expression could not be stimulated by TLR activation alone. Finally, we found that hyaluronan accelerates hIAPP deposition but reduces its cytotoxicity towards INS-1 cells. Together, our results suggest that hIAPP stimulates hyaluronan production in endothelial cells, which, in turn, promotes the formation of inert amyloid deposits, possibly to protect surrounding cells (including beta cells) from cytotoxicity.

### Hyaluronan synthesis by endothelial cells

Due to the reported proximity of hyaluronan [28] and hIAPP [11] to islet microvasculature, and our observed staining profiles, we propose that endothelial cells are a major producer of intra-islet hyaluronan. Upregulation of *Has* gene expression in immortalized islet endothelial cells was dependent on hIAPP aggregation and TLR2/4 signalling, as evidenced by Congo Red and OxPAPc treatment, respectively. A previously published study found that proinflammatory cytokines such as IL-1β, TNF-α, and TNF-β stimulate Has2 gene transcription and hyaluronan production in human umbilical vein endothelial cells (HUVECs) through the NFkB pathway [40]. These findings suggest that NFkB activation by TLR2/4 stimulation should be sufficient to induce *Has* transcription in other model systems. Furthermore, our previous investigation confirmed that OxPAPc attenuates hIAPP-mediated Il6 and Vcam1, known NFkB-regulated genes, and that LPS or Pam3CSK4 treatment restores them in MS-1 cells [11]. Despite this, direct TLR2/4 activation with LPS or Pam3CSK4 was insufficient to stimulate hyaluronan production in MS-1 cells in the present study. hIAPP functions as a more complex and promiscuous ligand than either LPS or Pam3CSK4, and perhaps differences in TLR signalling bias are vital in stimulating *Has2/3* expression *in vitro.* Furthermore, *Has2/3* regulation may be distinct in islet endothelial cells from other vascular beds, requiring additional coactivators beyond the classical NFkB signalling pathways documented in HUVEC cells.

Because statistically significant increases in MS-1 Has2/3 expression occurred only under the highly cytotoxic 20 µmol/l hIAPP treatment condition, survivor bias may be an important factor in our results. Rather than hIAPP directly upregulating *Has2/3* expression*, Has2/3-*high MS-1 cells may be more resilient than *Has2/3*-low cells. Since hyaluronan is a bulky extracellular polymer, cells that already express hyaluronan synthase may be physically protected from cytotoxic extracellular stimuli, such as IAPP protofibrils. Alternatively, signalling molecules released by neighbouring apoptotic cells may be a more potent stimulus of *Has2/3* expression and hyaluronan production than hIAPP aggregation itself.

### Hyaluronan mediates hIAPP fibrillogenesis

Our study reveals that hyaluronan stimulates amyloid fibril formation and attenuates hIAPP-mediated cytotoxicity on beta cells *in vitro*. Because protofibrils and hIAPP oligomers are highly cytotoxic and amyloid deposits are largely inert [42,43], islet endothelial cells may increase hyaluronan production to neutralize hIAPP and mitigate its cytotoxicity. Our observations align with Aβ studies showing that hyaluronan and related glycosaminoglycans stimulate fibril formation and inert plaque formation *in vitro* [34]. As with islet amyloid deposition, however, this mechanism does not appear sufficient to protect the brain *in vivo*. In fact, parietal cortex hyaluronan deposition positively correlates with the severity of Alzheimer’s neuropathology [41] in much the same way that islet amyloid burden correlates with worsened beta cell function [42]. A potential explaination for hyaluronan’s lack of protective effect *in vivo,* despite its ability to neutralize amyloid, is its reported immunomodulatory effects and its role in localized injury response [43,44].

High molecular weight (HMW) hyaluronan is commonly associated with immunomodulation and initial response to tissue damage [45,46], whereas hyaluronan fragmentation into low molecular weight (LMW) species is a biomarker of longstanding, unresolved injury and inflammation [43,44]. T2D and hyperglycemia are commonly associated with elevated LMW hyaluronan [31,33,44], a species that had no appreciable effect on hIAPP fibril formation in our thioflavin T assays. Therefore, local intra-islet hyaluronan production may initially accelerate hIAPP fibrilogenesis when it is primarily found in its HMW species, but its persistence and fragmentation into LMW hyaluronan *in situ* may result in loss of its protective, amyloid-neutralizing abilities. Instead, excessive islet hyaluronan production in hyperglycemia may perpetuate, or at least permit, local islet inflammation.

Studies using the hyaluronan synthase inhibitor 4-Methylumbelliferone (4-MU) have noted improved beta cell function *in vitro* [46]. Furthermore, 4-MU improves islet function and glucose homeostasis in db/db mice [24], and corrects tissue stiffness and reduces inflammation in a rodent model of type-1 diabetes [31]. Despite the clear benefits of hyaluronan reduction on islet structure and function in these three studies, none of the rodent models used expressed a fibrillogenic IAPP species. A recent study determined that 4-MU reduces the abundance of hyaluronan and fibrillar Aβ in the prefrontal cortices of APP/PS1 mice when compared with vehicle-treated littermates, but did not appear to degrade existing hippocampal Aβ plaques [47], suggesting that hyaluronan synthase inhibition could limit pathogenic fibrilogenesis in other tissue beds. It stands to reason that excessive hyaluronan synthesis can play both a protective and detrimental role in human islets. However, it is unclear whether the protective effect of amyloid neutralization outweighs the potential risk of an unresolved inflammatory state and hyaluronan fragmentation.

### Study limitations and future directions

We observed *Has* mRNA expression and hyaluronan production under basal and hIAPP-stimulated conditions in primary rat islet endothelial cells and MS-1 cells, but this may not be the sole source of intra-islet hyaluronan. Our focus on endothelial cells was intentional but likely did not capture all possible sources of hyaluronan in and around islet capillaries. Islets contain heterogeneous stromal vascular cell populations that also contribute to glycosaminoglycan production, including fibroblasts, vascular smooth muscle cells, and immune cells, which have been documented to produce substantial amounts of hyaluronan in other vascular beds [36,38,39]. In hyperglycemia, hyperinsulinemia, and inflammatory conditions, quiescent pancreatic stellate cells, a myofibroblast-like cell population, can activate and contribute to islet fibrosis and abnormal ECM production [48–50]. As such, pancreatic stellate and mesenchymal-like cells may also contribute to hyaluronan deposition in hIAPP-TG mice and in human T2D islets. Future experiments could measure the effect of hIAPP on hyaluronan-related gene expression and hyaluronan production from these stromal vascular cell populations, including stellate cells. By assessing each cell type’s ability to produce hyaluronan and its proximity to hyaluronan deposits, such experiments could prove vital for determining the source of excessive intra-islet hyaluronan production and identifying areas for therapeutic intervention.

Our study only utilized tissue samples and endothelial cells derived from male rodents, as well as INS-1 cells (XY) and MS-1 cells (sex unspecified). As the effect of hyaluronan on hIAPP fibril formation was assayed in a reductionist *in vitro* system, hyaluronan’s potential to accelerate inert amyloid aggregate deposition occurs independently of biological sex. While the current literature does not suggest any sex differences in islet hyaluronan deposition or amyloid formation, we acknowledge that this is an underrepresented research area and does not preclude a lack of sex dependence. Hyaluronan abundance, deposition, and localization may vary significantly between male and female islets, and these potential differences must be factored into future study designs. Furthermore, whether hIAPP localization and abundance differ by sex in human islets has not been investigated and remains a significant gap in islet amyloid research.

## Conclusions

Under healthy conditions, islets demonstrate no hIAPP aggregation and low levels of hyaluronan deposition. In T2D, both molecules accumulate between beta cells and microvessels. Our study reveals a functional link between hIAPP aggregation and hyaluronan production in islet endothelial cells, confirming that hIAPP can stimulate hyaluronan production from endothelial cells and that hyaluronan promotes hIAPP aggregation. Together, these findings suggest that localized hyaluronan production may be an acute protective response that mitigates hIAPP-induced cytotoxicity. However, this protective effect is likely insufficient to prevent amyloid-mediated toxicity and may even contribute to unresolved islet inflammation in chronic conditions like T2D. Future studies should consider the relative contributions of other stromal vascular cell types to islet hyaluronan production and examine the variability in hyaluronan synthesis, deposition, and abundance in tissue from T2D pancreata. By clarifying hyaluronan’s role in buffering amyloid toxicity in human islets, therapeutic strategies targeting hyaluronan synthesis may become viable strategies to improve beta cell health and function.

## Declaration of Interest, Funding and Acknowledgments

The authors declare that they have no conflicts of interest with the contents of this article.

No generative Artificial Intelligence (AI) tools were used in the preparation of the written or visual content of this manuscript.

Data is available from the corresponding author (RLHM) upon request.

This work was supported by the Department of Veterans Affairs, VA Puget Sound Health Care System (Seattle, WA) Merit Review I01-BX004063 (RLHM), National Institutes of Health grants R01 DK088082 (RLHM) and GM078114 (DPR), and the Seattle Institute for Biomedical and Clinical Research. JJC was supported by NIH T32 HL007028. The study sponsors/funders were not involved in the design of the study, the collection, analysis, and interpretation of data, or the writing of the report, and did not impose any restrictions on its publication.

We acknowledge Dr. Steven Kahn at VA Puget Sound Health Care System for the provision of hIAPP transgenic mouse pancreas and for helpful discussions during compilation of this manuscript.

## Author Contribution statement

JJC, ACA, PYJ, CC and RA performed the studies. JK, JJC, ACA, RA and RLHM analyzed the data. RLHM conceived and designed the project. JK and RLHM wrote the manuscript. JK, JJC, ACA, PYJ, CC, RA, DPR, and TNW interpreted data, provided expertise, critically revised, and approved the manuscript. RLHM is the guarantor and is responsible for the integrity of the work as a whole.

---

**Supporting Figure 1.**
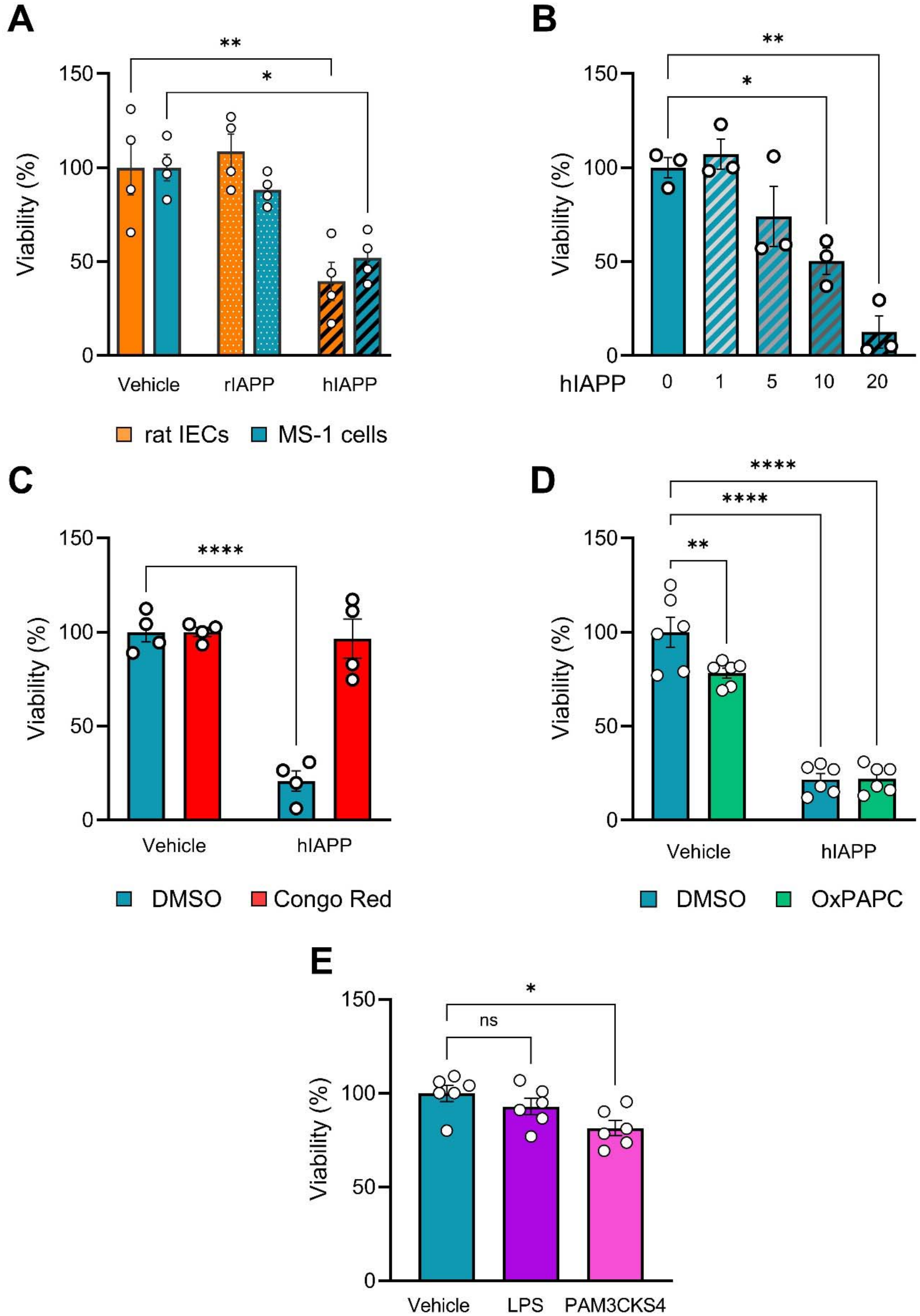
XTT viability assay of rat islet endothelial cells and MS-1 cells. (A) Primary rat islet endothelial and MS-1 cells after 48 hours of treatment with vehicle (Tris buffer), rat IAPP (rIAPP, 20 μmol/l) or hIAPP (20 μmol/l). n=4 cell preparations; (B) MS-1 cells after 48 hours of treatment with vehicle or 1-20 μmol/l hIAPP. n=5; (C and D) MS-1 cells treated with 200 µmol/l Congo Red or 30µg/ml OxPAPC in the presence or absence of hIAPP. n=4 cell passages for Congo Red, n=6 cell passages for OxPAPC experiments; (E) MS-1 cells treated with 10µg/ml LPS or Pam3CSK4. n=6 cell passages. All data are plotted as mean ± SD and were analyzed by an Ordinary one-way ANOVA with Dunnett’s multiple comparisons. Statistical significance is denoted by asterisks (* p<0.05, ** p<0.01, *** p<0.001, and **** p<0.0001).

**Supporting Figure 2.**
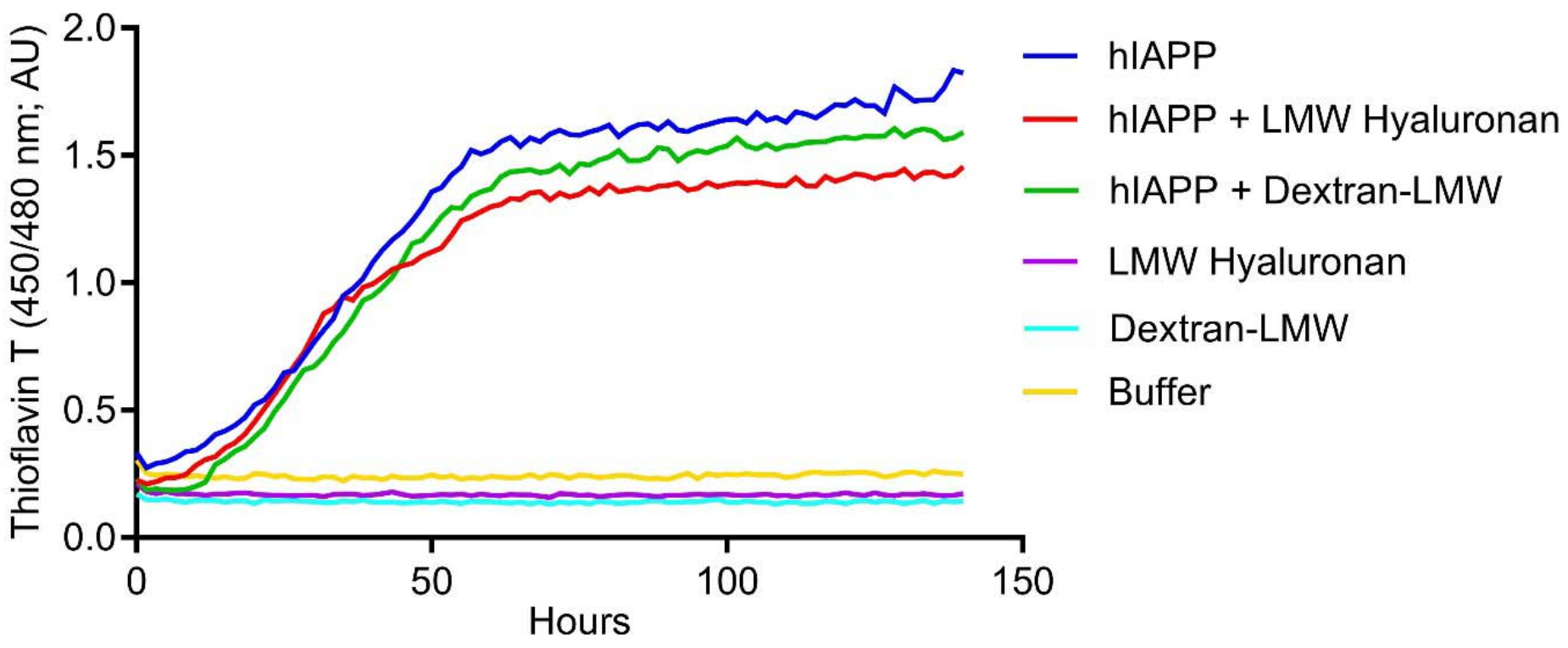
hIAPP Fibril formation assay. (A) Fibril formation over 132 hours as measured by Thioflavin T fluorescence (450/480nm) in the presence or absence of low molecular weight hyaluronan (HA) or size-matched dextran (Dex).

## References

[1] Kaido T, Yebra M, Cirulli V, et al. Regulation of Human β-Cell Adhesion, Motility, and Insulin Secretion by Collagen IV and Its Receptor α1β1. Journal of Biological Chemistry 2004;279:53762–9. 10.1074/jbc.M411202200.

[2] Ziolkowski AF, Popp SK, Freeman C, et al. Heparan sulfate and heparanase play key roles in mouse β cell survival and autoimmune diabetes. Journal of Clinical Investigation 2012;122:132–41. 10.1172/JCI46177.

[3] Nikolova G, Jabs N, Konstantinova I, et al. The vascular basement membrane: A niche for insulin gene expression and β cell proliferation. Dev Cell 2006;10:397–405. 10.1016/j.devcel.2006.01.015.

[4] Virtanen I, Banerjee M, Palgi J, et al. Blood vessels of human islets of Langerhans are surrounded by a double basement membrane. Diabetologia 2008;51:1181–91. 10.1007/s00125-008-0997-9.

[5] Wieland FC, van Blitterswijk CA, van Apeldoorn A, et al. The functional importance of the cellular and extracellular composition of the islets of Langerhans. J Immunol Regen Med 2021;13:100048. 10.1016/j.regen.2021.100048.

[6] Irving-Rodgers HF, Ziolkowski AF, Parish CR, et al. Molecular composition of the peri-islet basement membrane in NOD mice: A barrier against destructive insulitis. Diabetologia 2008;51:1680–8. 10.1007/s00125-008-1085-x.

[7] Brissova M, Shostak A, Fligner CL, et al. Human Islets Have Fewer Blood Vessels than Mouse Islets and the Density of Islet Vascular Structures Is Increased in Type 2 Diabetes. Journal of Histochemistry & Cytochemistry 2015;63:637–45. 10.1369/0022155415573324.

[8] Dai C, Brissova M, Reinert RB, et al. Pancreatic Islet Vasculature Adapts to Insulin Resistance Through Dilation and Not Angiogenesis. Diabetes 2013;62:4144–53. 10.2337/db12-1657.

[9] Townsend SE, Gannon M. Extracellular Matrix–Associated Factors Play Critical Roles in Regulating Pancreatic β-Cell Proliferation and Survival. Endocrinology 2019;160:1885–94. 10.1210/en.2019-00206.

[10] Kahn SE, D’Alessio DA, Schwartz MW, et al. Evidence of Cosecretion of Islet Amyloid Polypeptide and Insulin by β-Cells. Diabetes 1990;39:634–8. 10.2337/diab.39.5.634.

[11] Castillo JJ, Aplin AC, Hackney DJ, et al. Islet amyloid polypeptide aggregation exerts cytotoxic and proinflammatory effects on the islet vasculature in mice. Diabetologia 2022;65:1687–700. 10.1007/s00125-022-05756-9.

[12] Westermark P. Quantitative Studies of Amyloid in the Islets of Langerhans. Ups J Med Sci 1972;77:91–4. 10.1517/03009734000000014.

[13] Jurgens CA, Toukatly MN, Fligner CL, et al. β-Cell Loss and β-Cell Apoptosis in Human Type 2 Diabetes Are Related to Islet Amyloid Deposition. Am J Pathol 2011;178:2632–40. 10.1016/j.ajpath.2011.02.036.

[14] Ling W, Huang Y, Huang Y-M, et al. Pancreatic Angiopathy Associated With Islet Amyloid and Type 2 Diabetes Mellitus. Pancreas 2020;49:1232–9. 10.1097/MPA.0000000000001664.

[15] Law E, Lu S, Kieffer TJ, et al. Differences between amyloid toxicity in alpha and beta cells in human and mouse islets and the role of caspase-3. Diabetologia 2010;53:1415–27. 10.1007/s00125-010-1717-9.

[16] Meier DT, Tu LH, Zraika S, et al. Matrix metalloproteinase-9 protects islets from amyloidinduced toxicity. Journal of Biological Chemistry 2015;290:30475–85. 10.1074/jbc.M115.676692.

[17] Verchere CB, D’Alessio DA, Palmiter RD, et al. Islet amyloid formation associated with hyperglycemia in transgenic mice with pancreatic beta cell expression of human islet amyloid polypeptide. Proceedings of the National Academy of Sciences 1996;93:3492–6. 10.1073/pnas.93.8.3492.

[18] Hull RL, Zraika S, Udayasankar J, et al. Amyloid formation in human IAPP transgenic mouse islets and pancreas, and human pancreas, is not associated with endoplasmic reticulum stress. Diabetologia 2009;52:1102–11. 10.1007/s00125-009-1329-4.

[19] Meier DT, Morcos M, Samarasekera T, et al. Islet amyloid formation is an important determinant for inducing islet inflammation in high-fat-fed human IAPP transgenic mice. Diabetologia 2014;57:1884–8. 10.1007/s00125-014-3304-y.

[20] Koepke J, Mateus Gonçalves L, Andrade Barboza C, et al. Vascular Destabilization and Pericyte Detachment are Mediated by hIAPP Aggregation in Transgenic Mice 2026. 10.64898/2026.02.21.707196.

[21] Aplin AC, Aghazadeh Y, Mohn OG, et al. Role of the Pancreatic Islet Microvasculature in Health and Disease. Journal of Histochemistry & Cytochemistry 2024;72:711–28. 10.1369/00221554241299862.

[22] Castillo GM, Cummings JA, Yang W, et al. Sulfate Content and Specific Glycosaminoglycan Backbone of Perlecan Are Critical for Perlecan’s Enhancement of Islet Amyloid Polypeptide (Amylin) Fibril Formation. vol. 47. 1998.

[23] Hull RL, Peters MJ, Perigo SP, et al. Overall sulfation of heparan sulfate from pancreatic islet β-TC3 cells increases maximal fibril formation but does not determine binding to the amyloidogenic peptide islet amyloid polypeptide. Journal of Biological Chemistry 2012;287:37154–64. 10.1074/jbc.M112.409847.

[24] Templin AT, Mellati M, Soininen R, et al. Loss of perlecan heparan sulfate glycosaminoglycans lowers body weight and decreases islet amyloid deposition in human islet amyloid polypeptide transgenic mice. Protein Engineering, Design and Selection 2019;32:95–102. 10.1093/protein/gzz041.

[25] Nagy N, Kaber G, Sunkari VG, et al. Inhibition of hyaluronan synthesis prevents β-cell loss in obesity-associated type 2 diabetes. Matrix Biology 2023;123:34–47. 10.1016/j.matbio.2023.09.003.

[26] Hull RL, Bogdani M, Nagy N, et al. Hyaluronan: A Mediator of Islet Dysfunction and Destruction in Diabetes? Journal of Histochemistry and Cytochemistry 2015;63:592–603. 10.1369/0022155415576542.

[27] Bogdani M, Speake C, Dufort MJ, et al. Hyaluronan deposition in islets may precede and direct the location of islet immune-cell infiltrates. Diabetologia 2020;63:549–60. 10.1007/s00125-019-05066-7.

[28] Bogdani M, Johnson PY, Potter-Perigo S, et al. Hyaluronan and hyaluronan-binding proteins accumulate in both human type 1 diabetic islets and lymphoid tissues and associate with inflammatory cells in insulitis. Diabetes 2014;63:2727–43. 10.2337/db13-1658.

[29] Hull RL, Johnson PY, Braun KR, et al. Hyaluronan and Hyaluronan Binding Proteins Are Normal Components of Mouse Pancreatic Islets and Are Differentially Expressed by Islet Endocrine Cell Types. Journal of Histochemistry and Cytochemistry 2012;60:749–60. 10.1369/0022155412457048.

[30] Li Y, Nagira T, Tsuchiya T. The effect of hyaluronic acid on insulin secretion in HIT-T15 cells through the enhancement of gap-junctional intercellular communications. Biomaterials 2006;27:1437–43. 10.1016/j.biomaterials.2005.08.020.

[31] Nagy N, De La Zerda A, Kaber G, et al. Hyaluronan content governs tissue stiffness in pancreatic islet inflammation. Journal of Biological Chemistry 2018;293:567–78. 10.1074/jbc.RA117.000148.

[32] Nagy N, Sunkari VG, Kaber G, et al. Hyaluronan levels are increased systemically in human type 2 but not type 1 diabetes independently of glycemic control. Matrix Biology 2019;80:46–58. 10.1016/j.matbio.2018.09.003.

[33] Jiang D, Liang J, Noble PW. Hyaluronan as an Immune Regulator in Human Diseases. Physiol Rev 2011;91:221–64. 10.1152/physrev.00052.2009.

[34] Valle-Delgado JJ, Alfonso-Prieto M, de Groot NS, et al. Modulation of Aβ 42 fibrillogenesis by glycosaminoglycan structure. The FASEB Journal 2010;24:4250–61. 10.1096/fj.09-153551.

[35] Castillo GM, Ngo C, Cummings J, et al. Perlecan binds to the β-amyloid proteins (aβ) of Alzheimer’s disease, accelerates aβ fibril formation, and maintains aβ fibril stability. J Neurochem 1997;69:2452–65. 10.1046/j.1471-4159.1997.69062452.x.

[36] Evanko SP, Raines EW, Ross R, et al. Proteoglycan distribution in lesions of atherosclerosis depends on lesion severity, structural characteristics, and the proximity of platelet-derived growth factor and transforming growth factor-beta. Am J Pathol 1998;152:533–46.

[37] Livak KJ, Schmittgen TD. Analysis of relative gene expression data using real-time quantitative PCR and the 2(-Delta Delta C(T)) Method. Methods 2001;25:402–8. 10.1006/meth.2001.1262.

[38] Evanko SP, Potter-Perigo S, Bollyky PL, et al. Hyaluronan and versican in the control of human T-lymphocyte adhesion and migration. Matrix Biology 2012;31:90–100. 10.1016/j.matbio.2011.10.004.

[39] Gebe JA, Gooden MD, Workman G, et al. Modulation of hyaluronan synthases and involvement of T cell-derived hyaluronan in autoimmune responses to transplanted islets. Matrix Biol Plus 2021;9. 10.1016/j.mbplus.2020.100052.

[40] Vigetti D, Genasetti A, Karousou E, et al. Proinflammatory Cytokines Induce Hyaluronan Synthesis and Monocyte Adhesion in Human Endothelial Cells through Hyaluronan Synthase 2 (HAS2) and the Nuclear Factor-κB (NF-κB) Pathway. Journal of Biological Chemistry 2010;285:24639–45. 10.1074/JBC.M110.134536.

[41] Reed MJ, Damodarasamy M, Pathan JL, et al. Increased Hyaluronan and TSG-6 in Association with Neuropathologic Changes of Alzheimer’s Disease. Journal of Alzheimer’s Disease 2019;67:91–102. 10.3233/JAD-180797.

[42] Udayasankar J, Kodama K, Hull RL, et al. Amyloid formation results in recurrence of hyperglycaemia following transplantation of human IAPP transgenic mouse islets. Diabetologia 2009;52:145–53. 10.1007/s00125-008-1185-7.

[43] Ruppert SM, Hawn TR, Arrigoni A, et al. Tissue integrity signals communicated by highmolecular weight hyaluronan and the resolution of inflammation. Immunol Res 2014;58:186–92. 10.1007/s12026-014-8495-2.

[44] Bollyky PL, Bogdani M, Bollyky JB, et al. The role of hyaluronan and the extracellular matrix in islet inflammation and immune regulation. Curr Diab Rep 2012;12:471–80. 10.1007/s11892-012-0297-0.

[45] Singampalli KL, Balaji S, Wang X, et al. The Role of an IL-10/Hyaluronan Axis in Dermal Wound Healing. Front Cell Dev Biol 2020;8. 10.3389/fcell.2020.00636.

[46] Bollyky PL, Falk BA, Wu RP, et al. Intact extracellular matrix and the maintenance of immune tolerance: high molecular weight hyaluronan promotes persistence of induced CD4+CD25+ regulatory T cells. J Leukoc Biol 2009;86:567–72. 10.1189/jlb.0109001.

[47] Amontree M, O’Leary J, Wonnenberg P, et al. 4-methylumbelliferone attenuates amyloid pathology and learning deficits in the APP/PS1 mouse model 2026. 10.64898/2026.05.21.726929.

[48] Nomiyama Y, Tashiro M, Yamaguchi T, et al. High Glucose Activates Rat Pancreatic Stellate Cells Through Protein Kinase C and p38 Mitogen-Activated Protein Kinase Pathway. Pancreas 2007;34:364–72. 10.1097/MPA.0b013e31802f0531.

[49] Yang J, Waldron RT, Su H-Y, et al. Insulin promotes proliferation and fibrosing responses in activated pancreatic stellate cells. American Journal of Physiology-Gastrointestinal and Liver Physiology 2016;311:G675–87. 10.1152/ajpgi.00251.2016.

[50] Ryu GR, Lee E, Chun HJ, et al. Oxidative stress plays a role in high glucose-induced activation of pancreatic stellate cells. Biochem Biophys Res Commun 2013;439:258–63. 10.1016/j.bbrc.2013.08.046.

